# Filtering function of atrioventricular node during atrial fibrillation under autonomic nervous system modulation

**DOI:** 10.64898/2026.12.04.771426

**Authors:** Maxim Ryzhii, Elena Ryzhii

**Affiliations:** Department of Computer Science, University of Aizu, Aizu-Wakamatsu, 965-8580, Japan; Department of Anatomy and Histology, Fukushima Medical University, Fukushima, 960-1295, Japan

**Keywords:** Atrial fibrillation, Atrioventricular node, Dual-pathway conduction, Autonomic modulation, Interval statistics, Computational modeling

## Abstract

During atrial fibrillation (AF), the atrioventricular node (AVN) transforms rapid, irregular atrial activations into a slower sequence of His bundle activations. This study investigated how atrial input statistics, autonomic modulation, and dual-pathway conduction jointly determine this transformation. A compact, cell based model of the rabbit cardiac conduction system, incorporating transitional cells and fast and slow AV nodal pathways, was stimulated with synthetic atrial–atrial (AA) interval sequences with prescribed Pearson type IV distributions and short term autocorrelation. Simulations covered several mean AA intervals and different values of the autonomic control coefficient. Filtering was evaluated using interval distributions, mean interval scaling, activation counts, coefficients of variation, and the proportions of impulses blocked or conducted. Filtering occurred at successive stages: the transitional region omitted incoming impulses, while the downstream pathways introduced additional conduction block. The relative contributions of the fast and slow pathways depended on the input interval and autonomic state. Selective slow pathway blockade produced a greater reduction in His bundle transmission than fast pathway blockade under the investigated conditions. Multimodal His bundle interval distributions also occurred in the single-pathway configuration, showing that multimodality alone does not establish dual-pathway conduction. Mean-interval scaling, transmission, and relative variability exhibited distinct dependencies on the input and autonomic state. These results show that AVN filtering during AF is a multicomponent, state dependent process that requires complementary statistical measures for its characterization.

## 1. Introduction

Atrial fibrillation (AF) is characterized by rapid and irregular atrial activation, which imposes a highly variable sequence of electrical impulses on the atrioventricular node (AVN). The AVN protects the ventricles from excessively rapid atrial activation by delaying and blocking a substantial proportion of incoming impulses. The ventricular response during AF depends not only on the average atrial activation rate but also on the temporal structure of atrial input and the dynamic electrophysiological properties of the AVN. Previous clinical studies have demonstrated that the statistical characteristics of atrial and ventricular interval series contain information about AV nodal conduction and can be used to investigate changes in the ventricular response during AF [1, 2]. From a signal-processing perspective, the AVN can therefore be considered a nonlinear, state-dependent filter that transforms an irregular input sequence of atrial activations into a slower sequence of His bundle activations.

The filtering function of the AVN arises from several interacting mechanisms, including recovery of excitability after activation, conduction delay, concealed conduction, and interactions between distinct conduction nodal pathways. Concealed conduction occurs when an impulse penetrates the AVN but fails to propagate through the entire node, while nevertheless modifying the conduction of subsequent impulses. Experimental studies of rabbit AV nodal myocytes have demonstrated the importance of electrotonic interactions in this process [3], and subsequent theoretical work has investigated how these interactions contribute to the irregular ventricular response during AF [4]. The AVN may also exhibit dual-pathway conduction, conventionally associated with a fast pathway (FP), characterized by relatively rapid conduction and a longer effective refractory period, and a slow pathway (SP), characterized by slower conduction and a shorter effective refractory period. Experimental investigations and mathematical models have shown that interactions between these pathways can substantially influence both the timing and probability of impulses reaching the His bundle [5]. Therefore, AV nodal filtering cannot be fully described by a single fixed refractory period or a constant ratio between the atrial and ventricular activation rates.

Mathematical models provide a way of looking at these mechanisms in a controlled environment which is difficult to achieve in the clinical recordings. Detailed electrophysiological models incorporate the properties of different AVN cell types and their spatial organization, thereby providing a mechanistic basis for simulating conduction and block [6]. Other approaches represent AV nodal function using statistical or phenomenological models, whose parameters can be estimated from electrocardiographic recordings during AF [7, 8]. These models have enabled the analysis of ventricular interval distributions, the estimation of pathway-specific refractory properties, and the investigation of pathway switching. An additional methodological consideration is the generation of realistic atrial–atrial (AA) interval series. Climent et al. [2] demonstrated that both the probability distribution and autocorrelation structure of atrial intervals influence the resulting ventricular interval distribution. Realistic simulation of AV nodal filtering requires more than a fixed mean atrial rate: variability, distributional properties, and temporal correlations of the input sequence must also be considered.

The autonomic nervous system (ANS) is another source of variability in AV nodal function. Changes in autonomic tone can modify conduction velocity and refractory properties, altering the AVN response to a given atrial activation sequence. Recent modeling studies have explicitly incorporated autonomic tone into network representation of the human AVN and utilized electrocardiographic interval-series characteristics to investigate autonomic-associated changes in conduction during AF [9]. Nevertheless, the relationships between autonomic modulation, pathway-specific conduction, and the statistical properties of the transmitted activation sequence remain complex. In particular, changes in the mean His bundle interval do not necessarily correspond to proportional changes in interval variability or in the fraction of atrial impulses conducted through the node. Furthermore, the contributions of the FP and SP may depend on the mean atrial interval and the electrophysiological state of the pathways. A systematic analysis should therefore distinguish rate filtering from the transformation of interval variability and from the probability of successful impulse transmission.

In this study, we investigate the filtering function of the AVN during AF using a compact computational model of the rabbit cardiac conduction system with dual pathway [10, 11, 12]. The model is based on the two-variable Aliev–Panfilov excitation equations and represents the sinoatrial node, transitional atrial tissue, FP, SP, penetrating bundle, and His bundle. Autonomic modulation is represented by a control coefficient, *γ*, that modifies the refractory properties and intercellular coupling of the model cells. The AVN is stimulated using synthetic AA interval sequences with prescribed statistical characteristics, including mean, standard deviation, skewness, kurtosis, and temporal correlations. This enables examination of autonomic modulation effects while keeping atrial input sequences comparable across simulations.

The main objective is to quantify how the mean AA interval and the ANS control coefficient jointly affect AV nodal filtering and to determine how the two pathways contribute to this behavior. Simulations are performed for the intact AVN and for configurations in which conduction in either the SP or the FP is selectively blocked. Filtering is assessed at the transitional region and at the His bundle using ratios of mean activation intervals, standard deviations, and coefficients of variation, together with the fraction of atrial impulses transmitted through the conduction system. The analysis also examines proportions of impulses blocked in the transitional region and within the AVN, as well as pathway-specific contributions to His bundle activation. By comparing these measures across atrial input rates, autonomic states, and pathway configurations, the study aims to clarify how ANS-dependent changes in excitability and conduction reshape the output sequence rate and variability. This framework provides a mechanistic basis for examining AV nodal filtering as a multicomponent signal transformation process rather than solely as a reduction in the average activation rate.

## Model and methods

### 1.1. Cardiac conduction model of AVN with dual pathway

Figure 1 shows the extended AV node model used in this study. The model is based on our model of the rabbit AVN [10], where the pacemaking and excitable model cells are represented by the same set of reaction-diffusion ordinary differential equations [13]

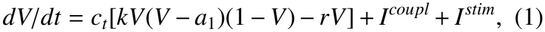

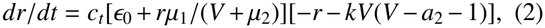

where *V* is the dimensionless transmembrane potential, *r* is the gate variable, *c*_*t*_ is the time scaling coefficient, and *k* corresponds to the magnitude of the transmembrane current. Parameters ϵ_0_, *a*_1_, *a*_2_, *µ*_1_, and *µ*_2_ represent the action potential shape and the restitution property of the cardiac tissue. For excitable cells, *a*_1_ > 0 represents the excitation threshold, and for sinoatrial and AV nodal natural pacemakers *a*_1_ < 0 sets the intrinsic oscillation frequency [14]. The pacemaking cells are gray-shaded in Fig. 1. *I*^*coupl*^ and *I*^*stim*^ are the diffusive current accounting for the intercellular coupling asymmetry determining antegrade–retrograde conduction differences [10] and the current of external stimulus applied to the TC1 model cell.

**Figure 1:**
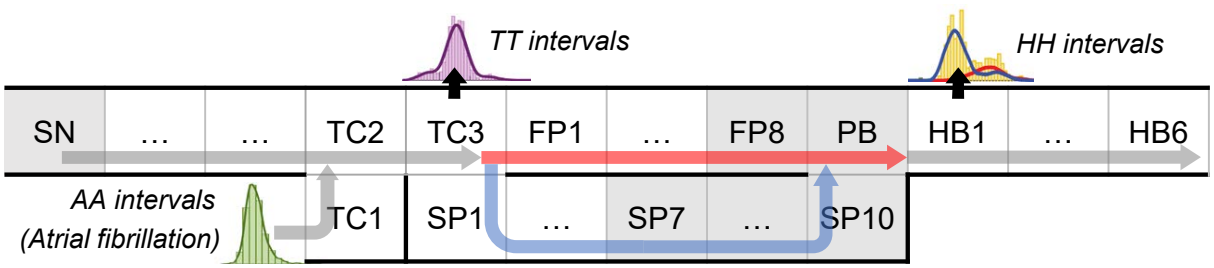
Schematic representation of the rabbit atrioventricular node model. SN - sinus node, TC - transitional atrial muscle cells, FP - fast pathway cells, SP - slow pathway cells, PB - penetrating bundle cell, HB - His bundle cells. Thick vertical arrows denote places of stimuli application for atrial and His bundle pacing. The arrows within the structure correspond to normal conduction. The gray shading marks pacemaker cells. The black upward arrows indicate sites of TC-TC (TT) and HB-HB (HH) intervals measurement.

**Figure 2:**
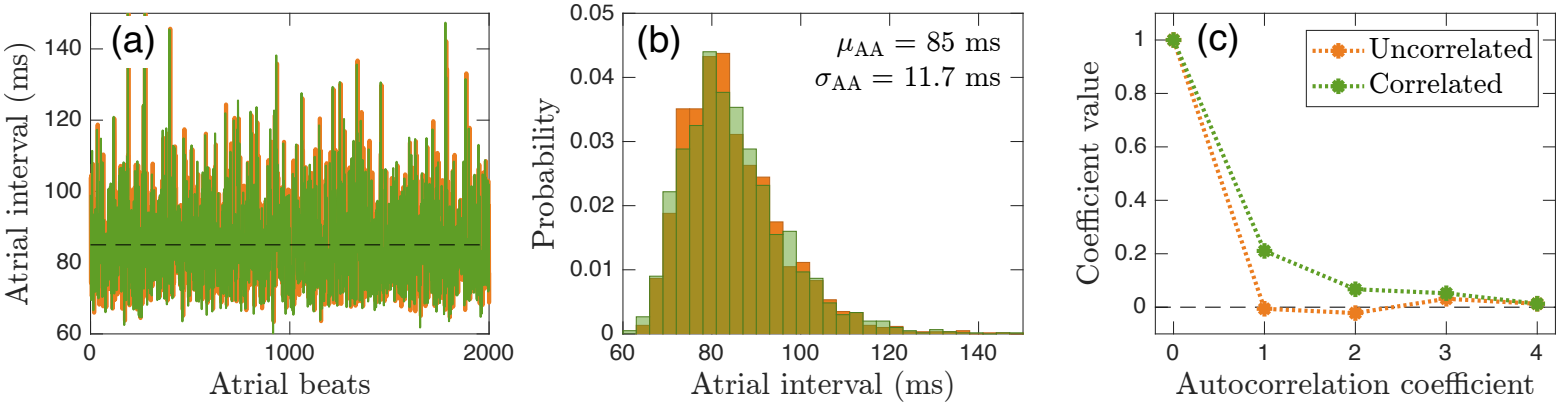
(a) Generated uncorrelated (orange) and correlated AA (green) interval series with Pearson type IV distribution. (b) Standard histograms. (c) Autocorrelation coefficients.

### 1.2. Effect of autonomic nervous system on the AVN function

The influence of the ANS on the conduction system was implemented by the inclusion of a control coefficient *γ* into Eq. 2, allowing simultaneous variation of the parameters *µ*_1_ and *µ*_2_ determining the refractoriness of the model cells:

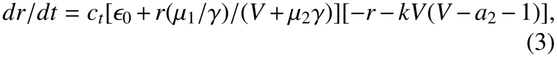

The coefficient *γ* represents the combined effect of the sympathetic and parasympathetic tones [11, 12]. In the simulations, the coefficient *γ* was varied simultaneously in all model cells from the sinus node (SN) to the penetrating bundle (PB), affecting refractory times, conduction velocity, and intrinsic frequency of SN and AV nodal pacemakers [15]. The *γ* = 1.0 corresponds to an augmented sympathetic tone state with increased sinus rhythm. Smaller *γ* values mean enhancement of sympathetic tone leading to a shorter refractory period and action potential duration of the affected model cells, ERP of both pathways, AV nodal conduction time, and higher intrinsic rates of the sinoatrial and AV nodal pacemakers [16]. Larger values of *γ* correspond to the dominating parasympathetic tone, resulting in an opposite effect within the conduction system model with normal sinus rhythm at *γ ≃* 1.7 and bradycardia at *γ ≃* 2.0.

### 1.3. Calculation of effective refractory periods

The conventional S1S2 protocol for determining the effective refractory period (ERP) consists of applying a train of basic stimuli S1 at a constant cycle length, followed by a premature test stimulus S2. The S1–S2 coupling interval is progressively decreased until propagation of the test impulse fails. The ERP is defined as the longest S1–S2 interval at which propagation fails, or equivalently, the shortest interval at which conduction is observed, within the temporal resolution of the protocol. In AV nodal studies, the basic cycle length must be selected to establish a reproducible functional state, since refractoriness depends on the preceding activation history.

During AF, the mean atrial cycle length may be substantially shorter than the SN cycle length. Consequently, an ERP measured using a sinus-rhythm-based basic cycle length may not adequately characterize the rate-dependent refractory properties of the AV node under AF conditions. Moreover, AV nodal refractoriness depends on both the basic cycle length and the preceding activation history, and the relationship between the measured ERP and the basic pacing rate is not necessarily monotonic [17, 18].

On the other hand, directly using the mean AF interval as the basic S1–S1 interval may not be feasible, because some stimuli fail to propagate to downstream AV nodal sites. To address this limitation, we used a modified S1S2 protocol in which the basic stimulation interval was selected with reference to the mean AA interval during AF. For each ANS coefficient *γ*, preliminary simulations were performed to determine the shortest feasible basic S1–S1 interval. This procedure provides an AF-relevant conditioning interval while ensuring reproducible propagation to the measurement site.

Thirty consecutive S1 stimuli were applied to the TC1 model cell, beginning with an S1–S1 interval shorter than the minimum mean atrial cycle length *µ*_AA_ considered in the AF simulations. The interval was then progressively increased. The shortest feasible basic cycle length was determined separately for the two measurement sites, TC3 and HB1. It was defined as the minimum S1–S1 interval at which the last ten consecutive S1 stimuli propagated to the respective measurement site with 1:1 conduction. Then the ERPs of the transitional cells and the His bundle were subsequently determined using a conventional decremental S1–S2 protocol with the basic S1–S1 interval fixed at the corresponding shortest feasible value.

The resulting values are referred to as ERPs relative to the mean AA value (*ERP*_AA_). These values represent estimates of refractoriness rather than precise ERP values during AF. The protocol accounts for the mean AA interval but does not reproduce the irregular sequence of atrial activations or the associated variations in activation history observed during AF. This approach provides a more relevant estimate for the present study than an ERP obtained using a basic cycle length corresponding to sinus rhythm.

Pathway-specific ERPs were determined separately by computationally blocking either the FP or the SP. This was achieved by setting the coupling (diffusion) coefficient to zero at an intermediate location along the respective pathway. This blocking simulates targeted pathway ablation or modification as implemented in clinical and experimental settings. This modification does not completely eliminate the conductivity of the affected pathway. The remaining segments continue to absorb a portion of the incoming electric pulse energy, thereby influencing overall nodal conductivity. Additionally, spontaneous impulses generated by SP7 to SP10 cells of the AV nodal pacemaker (Fig. 1) may contribute to SP antegrade conduction in the His bundle, even in the case of SP blocking. The AVN model inherently incorporates both electrophysiological effects. However, the impact of the latter effect is negligible because it occurs infrequently.

### 1.4. Generation of realistic atrial-atrial interval series during AF

Atrial interval sequences were generated to reproduce the statistical and temporal characteristics of experimentally observed atrial activity. For each simulation, *N* = 2000 atrial intervals *AA*_*n*_ were initially generated as independent random variables from a Pearson Type IV distribution [19]. This distribution was selected because it allows simultaneous control of the first four moments of the interval distribution, including mean, standard deviation, skewness, and kurtosis [2].

In the absence of sufficient experimental data characterizing mean AA interval *µ*_AA_ statistics during rabbit AF, the mean AF interval was estimated by scaling human AF intervals according to the ratio of normal sinus rates. This approximation was used to define a physiologically plausible range for the simulations rather than to establish a quantitative interspecies relationship. We referred to the AF simulations based on patients’ data [2] where *µ*_AA_ was set to 155 ms with standard deviations *σ*_AA_ of approximately 10, 13, and 20% of the AA mean (15, 20, and 30 ms, respectively), and the human AV nodal ERP of about 300 ms [20], which is twice the mean AA interval value.

Since the normal sinus heart rate of the rabbit is 2 to 2.5 times that of humans (166 versus 70 bpm), we assume the same ratio was maintained for rabbit AF parameters. Thus, for the rabbit AV nodal ERP affected by ANS in the range 90–140 ms, we assumed that the mean AA interval values for rabbit heart fall within 60–110 ms range. For the main calculations in this study, the selected values of the mean AA interval *µ*_AA_ are 60, 85, and 110 ms, with constant variability *σ*_AA_/µ_AA_ = 0.138, which yields standard deviation *σ*_AA_ = 8.3, 11.7, and 13.8 ms, respectively. Additionally, to observe the individual pathway blocking efficiency under the effect of varying ANS state we also considered *µ*_AA_ in 45– 125 ms range with 10 ms step. Though the latter range is beyond normal physiological conditions, it gives additional mechanistic insight into the AV nodal filtering function.

The initial uncorrelated distributions were specified with skewness 1.7, and kurtosis 13. These parameters were selected through preliminary calibration to compensate for the reduction in skewness and kurtosis caused by the subsequent temporal-correlation transformation, targeting actual correlated skewness and kurtosis 1.5 and 8, respectively [2].

To obtain realistic AF series, temporal correlation was introduced by applying a finite moving-average transformation to the independently generated sequence. From the initial original Pearson Type IV sequence *AA*_*n*_, the correlated atrial interval sequence *AAc*_*n*_ was calculated as

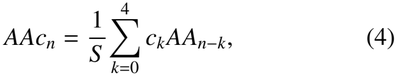

where 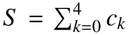 is a normalization factor and *c*_*k*_ are the filter coefficients. The normalization approximately preserves the mean of the input sequence. The first coefficient was fixed at *c*_0_ = 1, whereas the remaining coefficients were determined numerically to reproduce the experimentally observed temporal correlation.

The target autocorrelation function was specified as ρ_target_(*k*) = [1.00, 0.28, 0.10, 0.02, 0.01] for lags *k* = 0, …, 4, respectively [2].

The filter coefficients (*k* > 0) were optimized by minimizing the squared difference between the autocorrelation function measured from the generated correlated sequence and the target autocorrelation function,

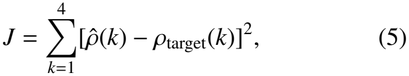

where 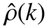 denotes the sample autocorrelation at lag *k*. The autocorrelation of the resulting sequence was calculated as

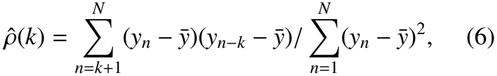

where 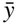 is the sample mean. The optimization was performed using a derivative-free numerical minimization procedure, and nonnegative filter coefficients were imposed. The optimized coefficients were then used to generate the final atrial interval sequence *AAc*_*n*_.

Because temporal filtering represents each output interval as a weighted combination of several consecutive input intervals, it alters both the temporal correlation and the marginal distribution of the sequence. In particular, weighted averaging reduces skewness and kurtosis relative to those of the original independent Pearson Type IV distribution. Therefore, the Pearson Type IV parameters were treated as pre-filter parameters and were calibrated empirically so that the final correlated sequence reproduced the desired distributional characteristics. The statistical properties of the final sequence were evaluated after filtering, including its mean, standard deviation, skewness, and kurtosis. A standard deviation *σ*_AA_ within approximately 5% of the target value was considered acceptable.

The resulting atrial interval sequences *AAc*_*n*_ therefore simultaneously reproduced the prescribed four statistical characteristics and the experimentally observed short-term temporal correlation structure.

It should be noted that experimental RR intervals do not always correspond to HH intervals, particularly those obtained in modeling, due to a number of factors, for example, due to Mobitz AV block.

### 1.5. Simulation details

Simulations were conducted in the MATLAB R2024b environment using the *ode23* function to solve ordinary differential equations with second- and third-order Runge-Kutta-Fehlberg formulas and automatic step-size control. The Pearson Type IV distribution was generated using the MATLAB function *pearsrnd* with the mean, standard deviation, skewness and kurtosis described above, and a fixed random-number seed to ensure reproducibility. The main model parameters corresponding to a normal case with ERP of FP greater than that of SP for anterograde excitation propagation [12] and based on rabbit experimental data [21, 22]. Additional details on the basic rabbit AVN model and its properties are also available in [10, 12].

## 2. Results

### 2.1. Dependence of effective refractory periods on autonomic nervous system state

Figure 3 illustrates how the autonomic nervous system coefficient *γ* affects the electrophysiological properties of the modeled AVN and how these changes relate to the statistical characteristics of atrial activity during AF.

**Figure 3:**
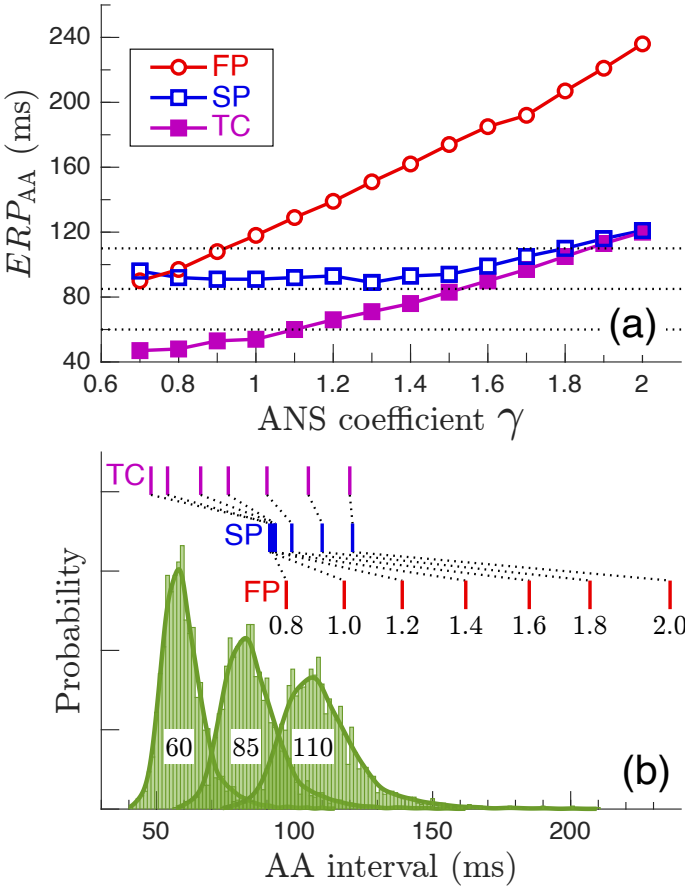
Autonomic dependence of AV nodal mean-AA-referenced effective refractory periods *ERP*_AA_ and atrial input interval distributions. (a) The ERPs of the fast pathway (FP), slow pathway (SP), and transitional cell (TC) region as functions of the autonomic nervous system coefficient *γ*. Horizontal dashed lines correspond to the selected *µ*_*AA*_ values. Increasing *γ* produced a pronounced prolongation of the FP ERP, whereas the SP ERP exhibited a comparatively moderate increase. (b) Probability distributions of the generated atrial–atrial (AA) intervals for mean intervals *µ*_*AA*_ = 60, 85, and 110 ms. Vertical lines indicate the corresponding *ERP*_AA_ of the TC, FP, and SP regions at the selected *γ* in the range 0.8 − 2.0.

Figure 3(a) shows the dependence of the mean-AA-referenced effective refractory periods *ERP*_AA_ of the FP, SP, and TC on *γ*. The influence of autonomic modulation is clearly nonuniform across the modeled AV nodal regions. The ERP values differ from those previously calculated for the same model parameters using the traditional S1S2 pacing method [12]. While the fast pathway *ERP*_AA_ dependence increases markedly with *γ*, as shown previously, the slow pathway *ERP*_AA_ dependence is substantially weaker, particularly at lower *γ*. The transitional cells *ERP*_AA_ dependence also increases with *γ*, but it has a greater divergence from the SP curve at smaller *γ*. Consequently changes in autonomic state will alter not just the overall refractory properties of the AVN but the relative electrophysiological properties of its various regions as well.

Figure 3(b) presents the distributions of atrial intervals generated for AF with mean AA intervals of 60, 85, and 110 ms. The *ERP*_AA_ reference lines indicate how the characteristic refractory times of the modeled AV nodal regions compare with the range of atrial intervals under these different ANS states.

Taken together, Fig. 3 establishes the relationship between autonomic state, regional AV nodal properties, and the temporal characteristics of atrial input. The autonomic coefficient *γ* changes the electrophysiological conditions under which atrial impulses encounter the AVN, while the AA interval distribution determines the temporal pattern of incoming excitation. The interaction between these factors forms the basis for the subsequent analysis of AV nodal filtering during AF.

### 2.2. Ladder diagrams of impulse propagation during AF

Figure 4 illustrates impulse propagation through the unmodified dual-pathway AVN for three mean atrial interval values, *µ*_*AA*_ = 60, 85, and 110 ms, at a constant ANS coefficient of *γ* = 1.1. In all three cases, the incoming atrial activation sequence is not transmitted one-to-one to the His bundle. Certain impulses fail to propagate through the transitional region, while others initiate antegrade conduction through the fast and slow pathways.

**Figure 4:**
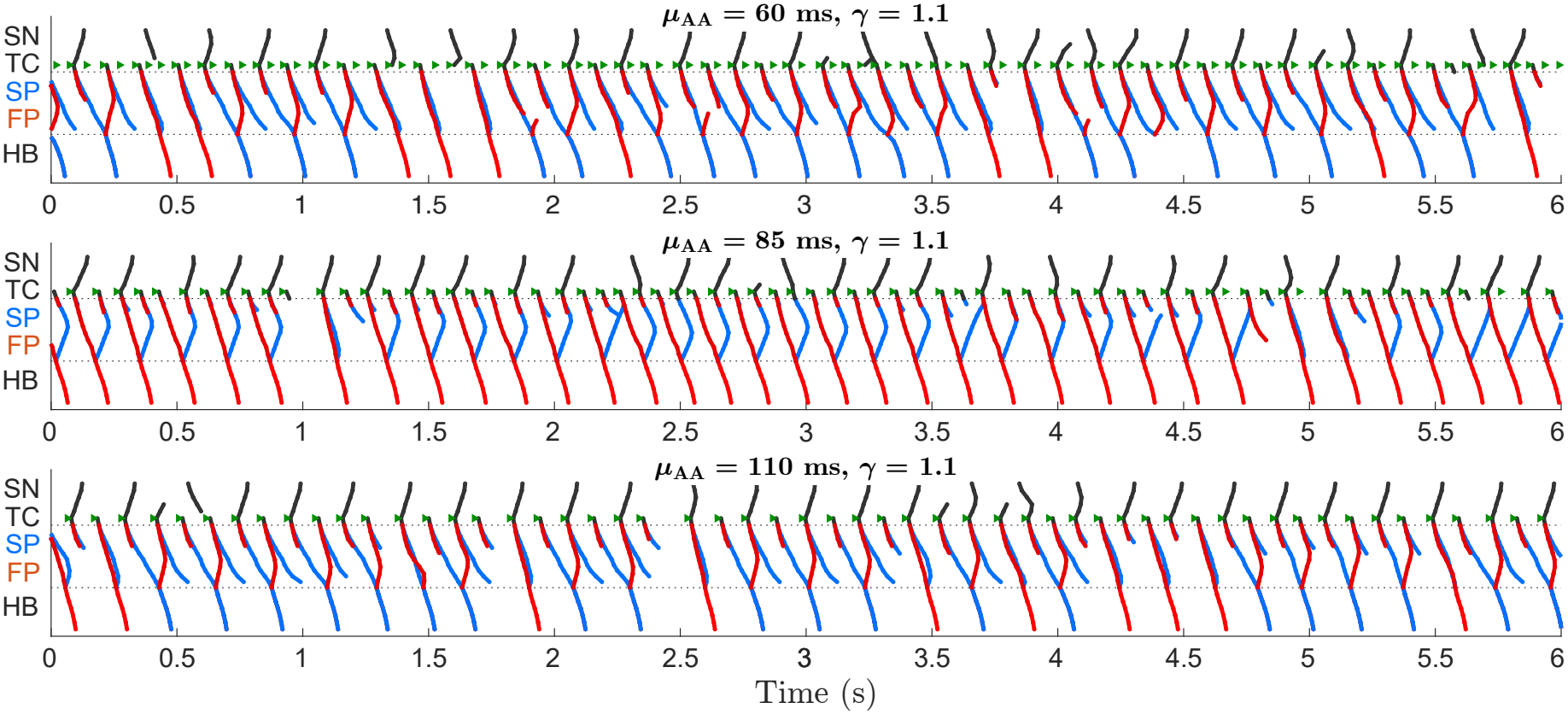
Ladder diagrams illustrating impulse propagation through the unmodified dual-pathway AVN for mean atrial intervals *µ*_*AA*_ = 60, 85, and 110 ms (top to bottom), at a fixed ANS coefficient of *γ* = 1.1. Green arrowheads indicate incoming atrial activations applied to TC1 cell. Red and blue traces represent propagation through the fast (FP) and slow (SP) pathways. The color of each His bundle activation indicates the pathway associated with its propagation. SN, TC, SP, FP, and HB denote sinus node, transitional region, slow pathway, fast pathway, and His bundle, respectively. The sinus node pacemaker remains active in the model but is overdriven by the AF input.

The ladder diagrams also illustrate retrograde propagation toward the sinus node following activation of the proximal AV nodal region. This retrograde activity is capable of overdriving the modeled sinoatrial node. At the His bundle, the output sequence represents the combined effects of primary filtering in the transitional region, pathway-specific refractoriness, conduction delay, and interactions between propagating wavefronts.

Both fast- and slow-pathway contributions are evident, as indicated by the red and blue traces. The relative occurrence of these contributions and the resulting His bundle activation pattern vary according to the mean atrial interval. Therefore, even at a fixed autonomic state, alterations in the temporal structure of the atrial input modify the propagation pattern through the AVN.

The influence of autonomic modulation at a fixed mean atrial interval of 85 ms is illustrated in Fig. 5. Variations in *γ* substantially alter the relative contributions of the two pathways to His bundle activation.

**Figure 5:**
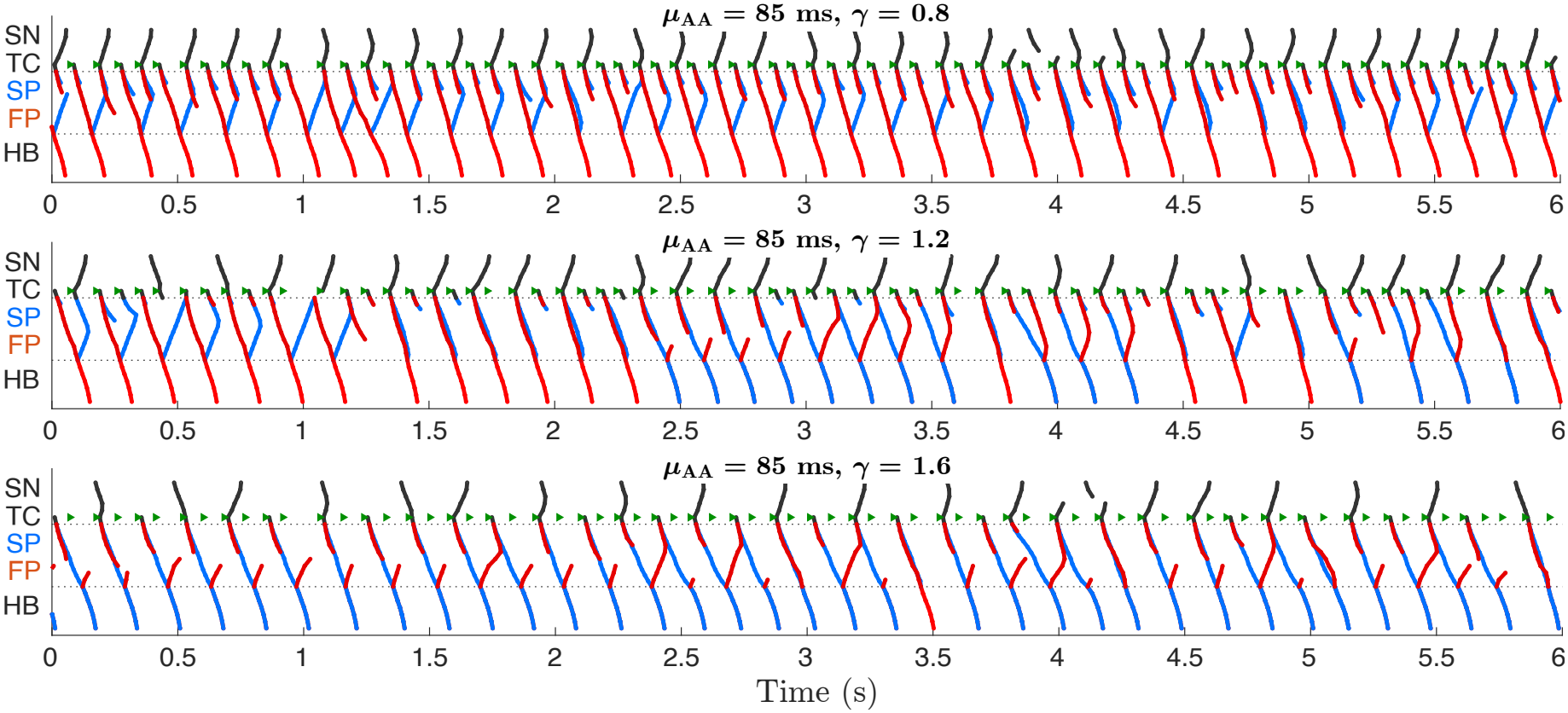
Ladder diagrams illustrating the effects of autonomic modulation on impulse propagation through the unmodified dual-pathway AVN at a fixed mean atrial interval of *µ*_*AA*_ = 85 ms. The ANS coefficient is *γ* = 0.8, 1.2, and 1.6 (top to bottom). Red and blue traces indicate propagation through the fast and slow pathways. Other symbols and conventions are as described in Fig. 4.

At *γ* = 0.8, which corresponds to enhanced sympathetic influence, the relatively short ERPs permit frequent activation of both pathways. Most of the impulses reaching the His bundle propagate through the FP, which conducts more rapidly.

At *γ* = 1.2, increased FP refractoriness reduces its contribution, while propagation through the SP remains relatively frequent. Consequently, His bundle activations exhibit a more pronounced alternation between the origins of the two pathways.

At *γ* = 1.6, the refractory periods of both pathways exceed the mean AA interval. The FP contribution is substantially reduced, and SP-mediated conduction becomes predominant. Increased refractoriness in the transitional region further contributes to the blockade of incoming impulses. Some impulses entering the pathways fail to propagate to the His bundle due to conduction termination or interaction with retrogradely propagating wavefronts. These examples demonstrate that autonomic modulation influences not only the number of impulses reaching the His bundle but also their pathway of origin and temporal organization.

Figure 6 presents a comparison of impulse propagation in the unmodified dual-pathway AVN and two configurations where conduction through one pathway is selectively blocked. Simulations were conducted at *µ*_AA_ = 85 ms and *γ* = 1.3.

**Figure 6:**
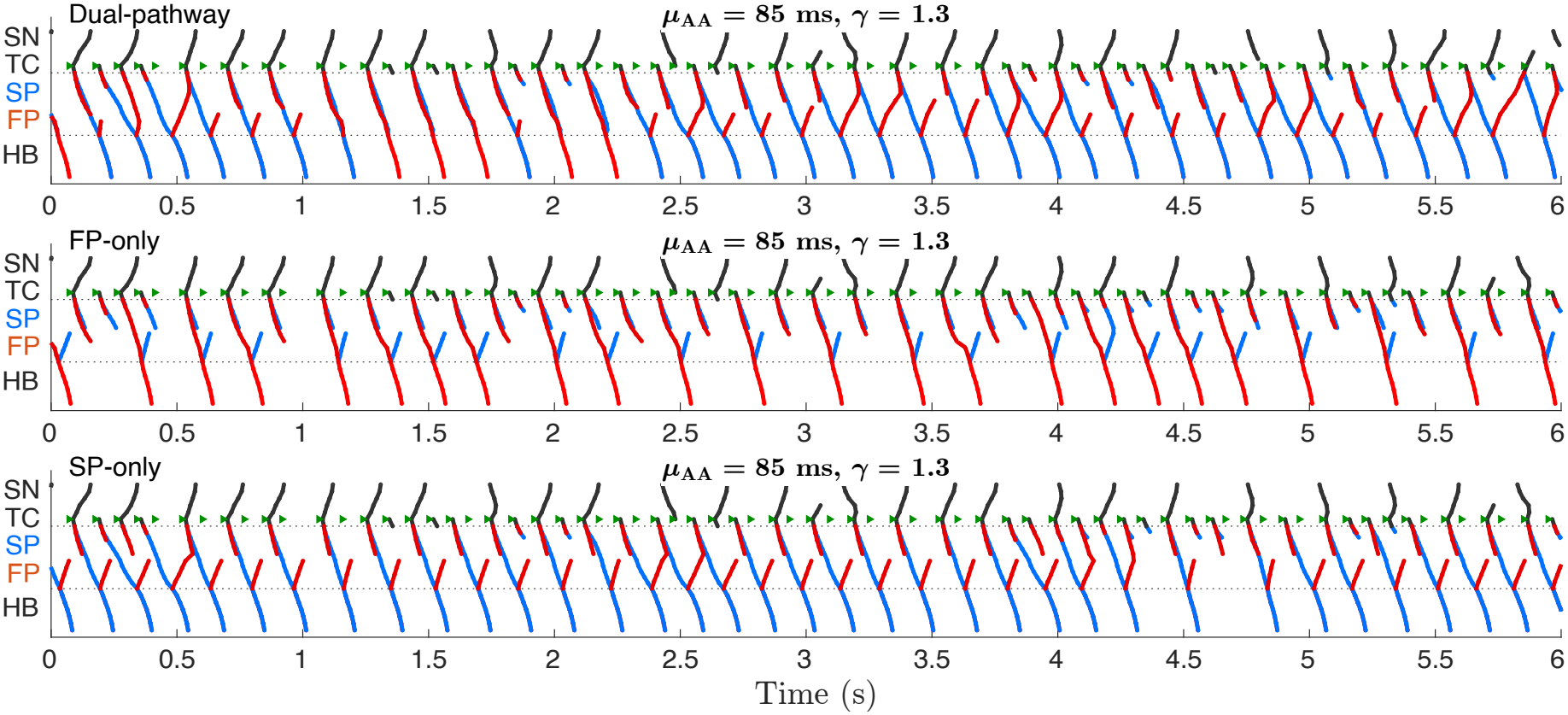
Comparison of ladder diagrams for the unmodified dual-pathway AVN (top), the FP-only configuration following selective blockade of SP conduction (middle), and the SP-only configuration following selective blockade of FP conduction (bottom). All simulations use *µ*_*AA*_ = 85 ms and *γ* = 1.3. Red and blue traces indicate propagation through the FP and SP. Other conventions are as described in Fig. 4.

In the unmodified configuration, His bundle activations predominantly result from SP conduction. When SP conduction is blocked (FP-only configuration), the remaining FP supports impulse transmission; however, the intervals between His bundle activations increase significantly. This indicates more intensive filtering when only the FP is available.

In contrast, blocking FP conduction (SP-only configuration) yields a His bundle activation pattern that closely resembles that of the unmodified node. Under these conditions, the SP alone supports a substantial proportion of the output conduction observed in the intact configuration. These results demonstrate that the two pathways contribute asymmetrically under the selected input and autonomic conditions. The functional significance of each pathway cannot be inferred solely from its classification as fast or slow.

### 2.3. Effects of the mean AA interval and ANS coefficient on interval distributions

Figure 7 compares the distributions of incoming AA intervals with the distributions of TT intervals measured at transitional cell TC3 for three mean atrial intervals and different ANS coefficient values.

**Figure 7:**
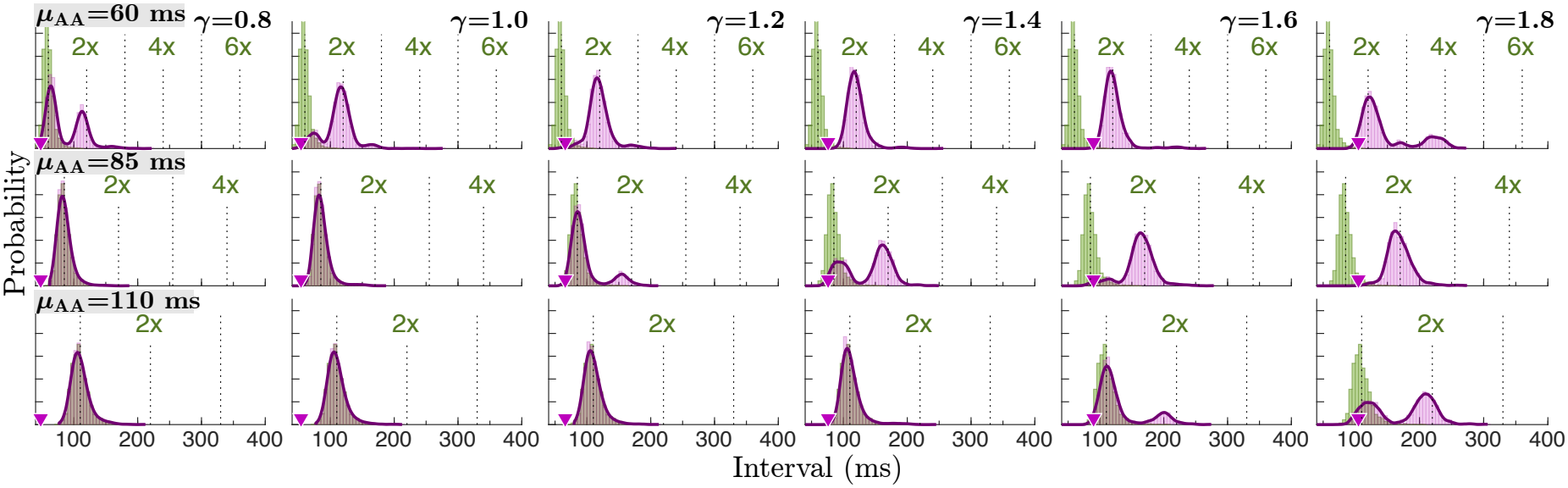
Distributions of incoming atrial–atrial (AA) intervals (green) and transitional-cell activation intervals (TT), measured at TC3 (magenta), for *µ*_AA_ = 60, 85, and 110 ms and different ANS coefficients *γ*. The vertical dotted lines and labels 2 ×, 4 ×, and 6× indicate multiples of the corresponding mean AA interval. Downward arrowheads indicate the mean-AA-referenced effective refractory period *ERP*_AA_ of the transitional region at TC3 cell. Overlapping AA and TT distributions appear darker.

For a fixed *µ*_AA_, the input distribution remains constant across different ANS states, while the TT distribution exhibits substantial changes in both shape and modal location. This demonstrates that interval filtering already occurs within the transitional region prior to the entry of impulses into the FP and SP.

The TT distributions often exhibit peaks or shoulders located near integer multiples of the mean AA interval. These features result from the failure of some incoming atrial impulses to activate TC3, causing the interval between successive TC3 activations to consist of two or more consecutive AA intervals. The relative prominence of these components is determined by both *µ*_AA_ and *γ*.

When the ERP of the transitional region is prolonged relative to the incoming AA intervals, a greater number of atrial activations are omitted, resulting in the TT distribution shifting toward larger multiples of *µ*_AA_. This effect is particularly apparent for shorter input mean intervals.

The observed distributions demonstrate that the mean interval alone does not adequately characterize the output of the transitional region. The filtering function of the transitional region depends on the relationship between the incoming interval sequence and the current refractory state. Notably, this primary filtering stage occurs upstream of the two pathways and is therefore independent of the subsequent availability of either pathway for conduction.

Figure 8 illustrates how the primary filtering in the transitional region is further modified by conduction through the fast and slow pathways in the unmodified AVN.

**Figure 8:**
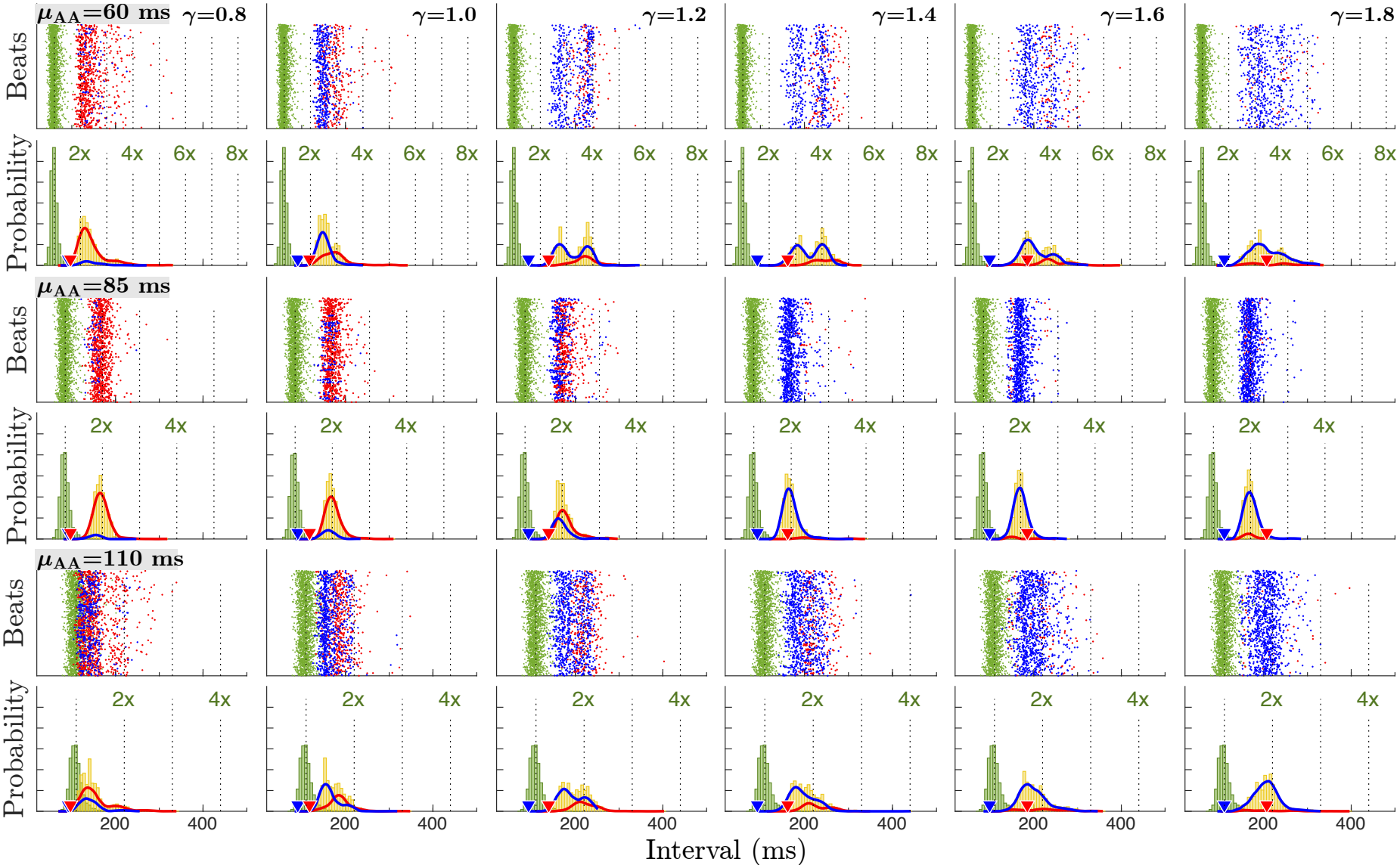
Interval distributions in the unmodified dual-pathway AVN for *µ*_AA_ = 60, 85, and 110 ms and different ANS coefficients *γ*. Top panels: distributions of incoming atrial activations (green) and His bundle activations conducted through the FP (red) and SP (blue). Bottom panels: histograms of incoming AA intervals (green) and combined HH intervals (yellow), together with fitted distributions associated with FP-mediated (red) and SP-mediated (blue) conduction. Vertical dotted guides indicate multiples of the corresponding mean AA interval. Red and blue downward arrowheads indicate the mean-AA-referenced effective refractory periods *ERP*_AA_ of the FP and SP, respectively.

The His bundle interval distributions differ substantially from the incoming AA distributions and reflect the combined effects of upstream filtering and pathway-dependent recovery. The contributions of the two pathways are distinguishable: conduction through the FP predominates at stronger sympathetic influence, whereas the relative SP contribution increases as *γ* increases.

The mean input interval also strongly affects the resulting HH distribution. For shorter input intervals, the HH histograms contain components extending toward approximately three or four multiples of the mean AA interval. At longer input intervals, the dominant components generally occur at lower multiples. The positions and relative amplitudes of these components additionally depend on the ANS state.

In several conditions, the HH distributions exhibit distinct multiple components or bimodality. These patterns reflect the interaction between the incoming activation sequence and pathway-specific refractory properties, rather than a simple proportional transformation of the AA or TT intervals.

Figure 9 shows the corresponding distributions for the FP-only configuration, following selective blockade of SP conduction. The resulting HH distributions differ from the incoming AA distributions and contain components at intervals approaching multiples of the mean AA interval. As in the unmodified configuration, the positions and relative amplitudes of these components depend on both *µ*_AA_ and *γ*. Importantly, multiple peaks and bimodal HH distributions remain observable even when only the FP is available for ordinary antegrade conduction. This shows that complex or bimodal HH distributions do not necessarily require simultaneous conduction through two functional pathways. Intermittent conduction through a single pathway, combined with the temporal structure of the incoming atrial sequence, can also generate such distributions.

**Figure 9:**
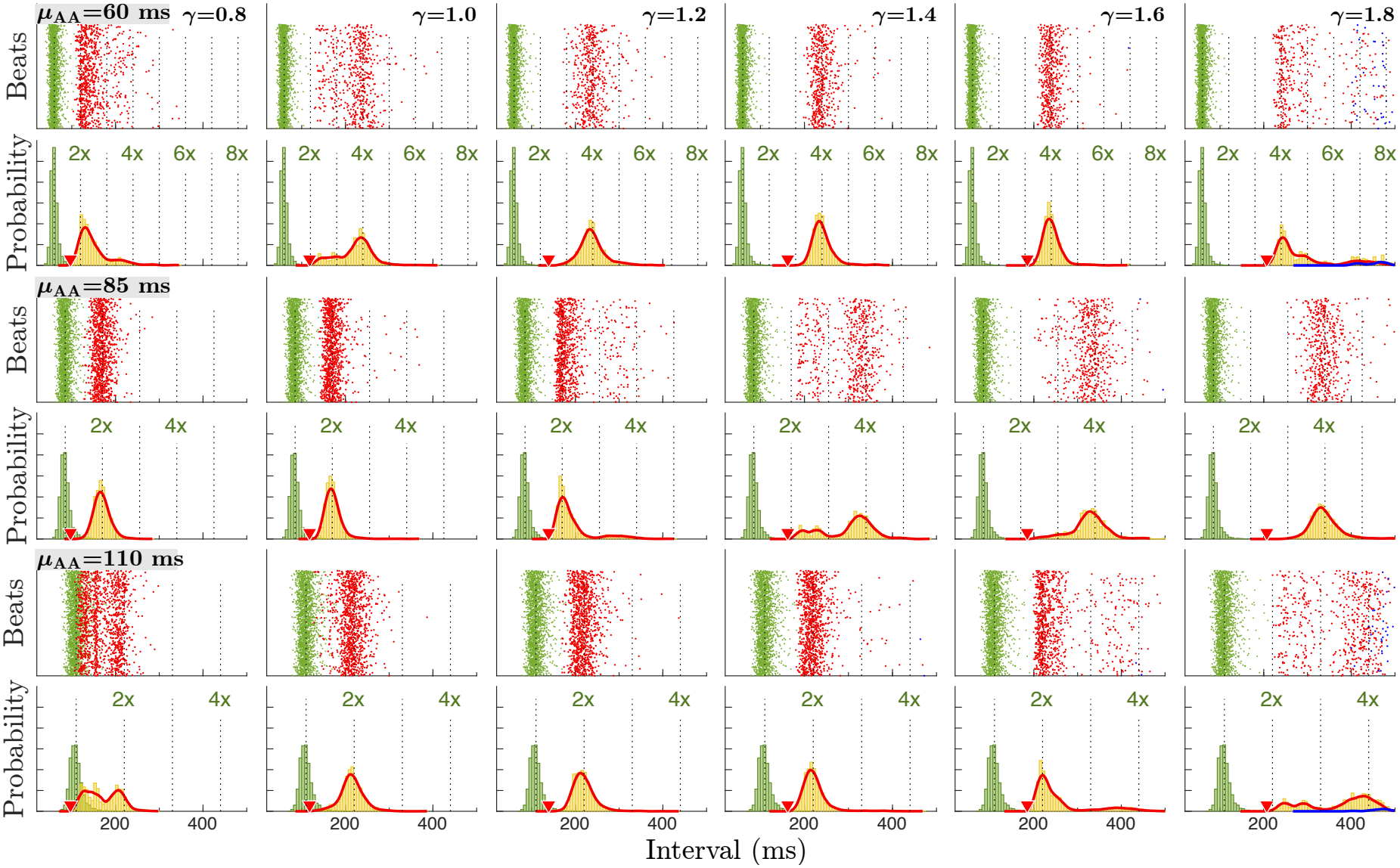
Interval distributions in the FP-only configuration, following selective blockade of SP conduction. Top panels: distributions of incoming atrial activations (green) and His bundle activations, predominantly conducted through the FP (red). Bottom panels: histograms of AA intervals (green) and combined HH intervals (yellow), together with the fitted FP-associated distribution (red), for *µ*_AA_ = 60, 85, and 110 ms and different ANS coefficients *γ*. Vertical dotted guides indicate multiples of the corresponding mean AA interval. Small numbers of SP-originated His bundle activations at *γ* = 1.8 and *µ*_AA_ = 60 and 110 ms result from spontaneous activity of the SP pacemaker cells.

A small number of SP-originated His bundle activations are present at *γ* = 1.8 for *µ*_AA_ = 60 and 110 ms. These events are attributed to spontaneous firing of SP pacemaker cells rather than ordinary antegrade conduction of atrial impulses through the SP.

Figure 10 presents the distributions corresponding to the SP-only configuration following selective blockade of FP conduction. In this configuration, the HH distributions show particularly distinct bimodal or multimodal structures that are more pronounced than those observed in the FP-only configuration across various combinations of *µ*_*AA*_ and *γ*. This is especially evident for *µ*_AA_ = 60 and 110 ms, although the prominence of the distribution components varies depending on the ANS state.

**Figure 10:**
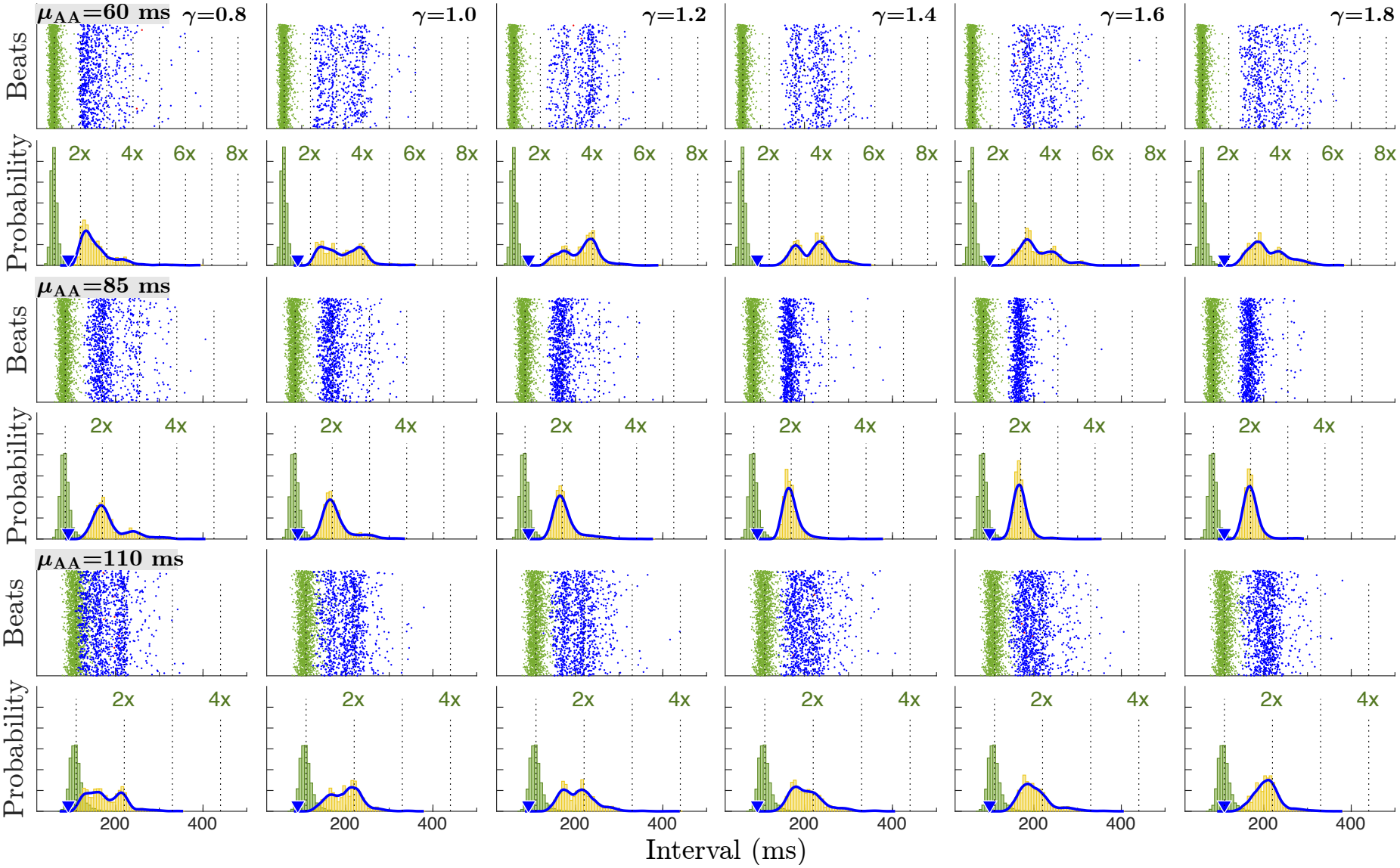
Interval distributions in the SP-only configuration, following selective blockade of FP conduction. Top panels: distributions of incoming atrial activations (green) and His bundle activations, conducted through the SP (blue). Bottom panels: histograms of AA intervals (green) and combined HH intervals (yellow), together with the fitted SP-associated distribution (blue), for *µ*_AA_ = 60, 85, and 110 ms and different ANS coefficients *γ*. Vertical dotted guides indicate multiples of the corresponding mean AA interval. Distinct bimodal or multimodal components of the HH distributions are visible under several input and autonomic conditions, despite the availability of only the SP for ordinary antegrade conduction.

The persistence of distinct multiple components when only one nodal functional pathway is available for ordinary antegrade conduction further demonstrates that bimodality does not necessarily result from switching between the fast and slow pathways. Instead, it can emerge through the interaction of the incoming atrial interval sequence with filtering in the transitional region and the recovery and conduction properties of a single available pathway. The positions and relative amplitudes of the distribution components depend on both the mean AA interval and ANS state.

### 2.4. Quantitative characterization of AVN filtering

Figure 11 summarizes how AV nodal filtering characteristics depend on the ANS coefficient *γ* for three mean atrial intervals and three nodal configurations.

**Figure 11:**
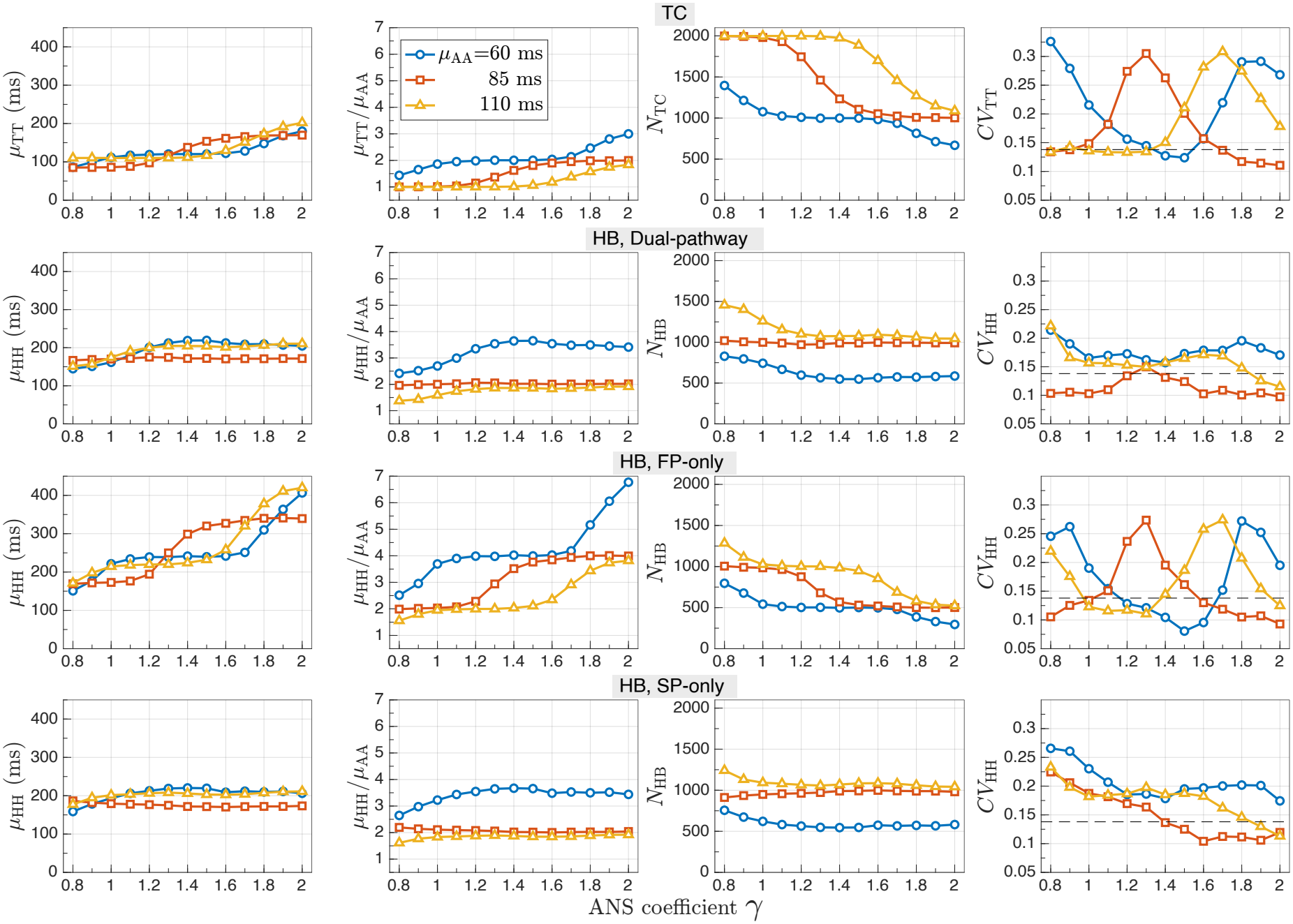
Dependence of AV nodal interval statistics and activation counts on the ANS coefficient *γ* for the selected mean atrial intervals *µ*_AA_ = 60, 85, and 110 ms. Columns, from left to right: mean TT or HH intervals (µ_TT_, *µ*_HH_), mean-interval scaling factors (µ_TT_/µ_AA_, *µ*_HH_/µ_AA_), numbers of activations reaching TC3 or HB1 (*N*_TC_, *N*_HB_), and coefficients of variation (*CV*_TT_, *CV*_HH_). Rows, from top to bottom: transitional region (TC3), His bundle in the unmodified dual-pathway configuration, His bundle in the FP-only configuration, and His bundle in the SP-only configuration. Dashed lines in the rightmost panels indicate the coefficient of variation of the incoming AA interval sequence, *CV*_AA_ = 0.138.

The upper row describes filtering in the transitional region. Both the mean TT interval and its normalized value, *µ*_TT_/µ_*AA*_, generally increase with *γ*, indicating progressively stronger filtering as the refractory properties of the transitional cells change. The increase in the scaling factor is most pronounced for the shortest input interval, *µ*_AA_ = 60 ms. For longer input intervals, the scaling factor remains closer to unity over part of the parameter range before increasing at higher values of *γ*. The corresponding number of TC3 activations decreases with increasing *γ*, although the magnitude of this change depends on the incoming mean interval. The coefficient of variation *CV*_TT_ exhibits a nonmonotonic dependence on the ANS state, demonstrating that changes in the mean interval are not accompanied by proportional changes in relative variability.

For the unmodified AVN, the mean HH interval and its normalized value, *µ*_HH_/µ_AA_, show a stronger dependence on the input mean interval. The normalized mean HH interval is highest for *µ*_AA_ = 60 ms, reaching approximately 3.5–3.7 over the intermediate-to-high range of *γ*. For *µ*_*AA*_ = 85 ms, it remains around 1.8–2.0, whereas for *µ*_AA_ = 110 ms it increases from approximately 1.4 to 1.9.

The number of His bundle activations is substantially lower than the number of activations reaching TC3, indicating additional filtering within the AV nodal pathways. The corresponding transmission fractions are approximately 0.3 for the 60 ms input condition, 0.5 for the 85-ms condition, and 0.5–0.7 for the 110 ms condition, depending on *γ*.

The variability of the HH output sequence exhibits more complex behavior than its mean interval. In particular, the *CV*_HH_ curves show nonmonotonic dependencies on *γ* and may lie either above or below the input reference value *CV*_AA_ = 0.138. Thus, increasing the mean HH interval does not necessarily correspond to a proportional increase or decrease in relative interval variability.

The single-pathway configurations further demonstrate the importance of pathway availability. In the FP-only configuration, increasing *γ* markedly increases the mean HH interval, particularly for the shortest input mean interval. For *µ*_AA_ = 60 ms, the normalized mean HH interval approaches approximately seven at the upper end of the plotted parameter range. The number of His bundle activations decreases correspondingly. The pronounced peaks in the *CV*_*HH*_ curves are consistent with the broad and sometimes bimodal HH distributions observed in both single-pathway configurations (Figs. 9 and 10), particularly the distinct multimodal patterns in the SP-only configuration.

In the SP-only configuration, the mean HH intervals and numbers of His bundle activations remain comparatively close to those of the unmodified node over much of the parameter range, particularly at higher values of *γ*. Nevertheless, the coefficient of variation remains dependent on the input mean interval and autonomic state, indicating that similarity in mean rate and transmission count does not necessarily imply identical interval statistics.

Taken together, these results demonstrate that AV nodal filtering is multidimensional. Changes in the ANS state and incoming atrial interval mean affect the average output rate, the number of transmitted activations, and the relative variability of the output sequence. These measures therefore provide complementary, rather than interchangeable, descriptions of nodal function.

### 2.5. Effect of selective pathway block relative to the dual-pathway configuration

Figure 12 compares the effects of selective pathway blockade to those of the unmodified dual-pathway AVN by examining the ratios of mean HH intervals and the ratios of His bundle activation counts.

**Figure 12:**
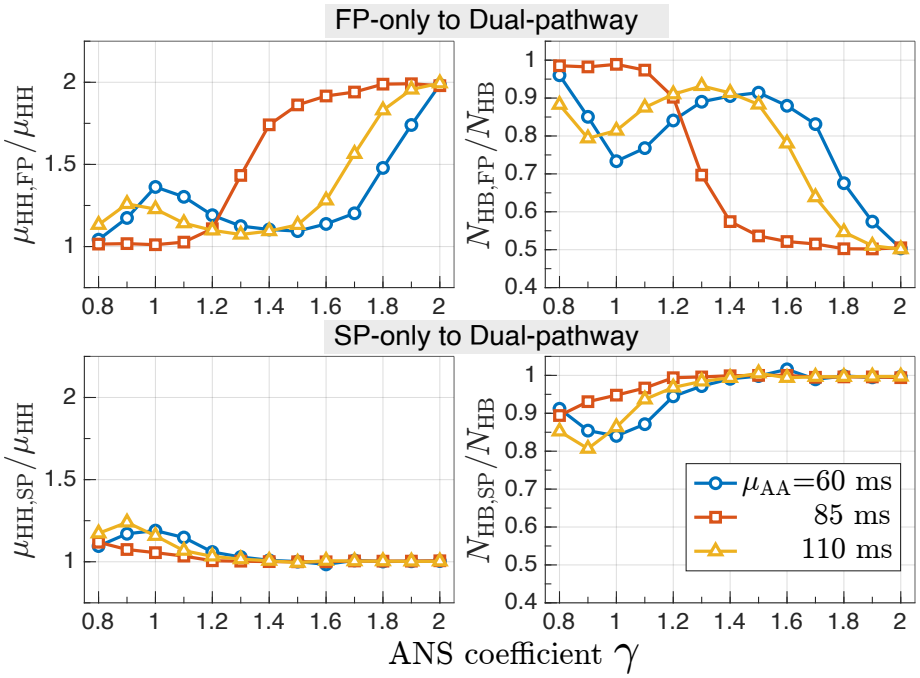
Effects of selective pathway blockade relative to the unmodified dual-pathway AVN for the three selected mean AA intervals, as functions of the ANS coefficient *γ*. Top row: FP-only configuration following SP blockade. Bottom row: SP-only configuration following FP blockade. Left column: ratios of mean HH intervals in the modified and unmodified configurations, *µ*_HH,modified_/µ_HH_. Right column: corresponding ratios of His bundle activation counts, *N*_HB,modified_/*N*_HB_. Values above unity in the left panels indicate longer mean HH intervals, whereas values below unity in the right panels indicate fewer His bundle activations relative to the unmodified configuration.

Following SP blockade, leaving only the FP available for antegrade conduction, the ratio of mean HH intervals increases with *γ*. At higher values of *γ*, the mean HH interval approaches approximately twice that in the unmodified configuration for all three input mean intervals. The corresponding ratio of His bundle activation counts decreases toward approximately 0.5. These concurrent changes indicate that blocking of SP can substantially reduce the output transmission rate, particularly under conditions of enhanced parasympathetic influence.

The magnitude and onset of this effect depend on the incoming mean AA interval. The influence of SP blockade is therefore not uniform across the investigated input conditions.

A different pattern is observed following FP blockade, leaving only SP available for antegrade conduction. As *γ* increases, both the mean HH interval ratio and the relative number of His bundle activations approach unity. Thus, at higher values of *γ*, the SP-only configuration produces a mean output interval and transmission count relatively close to those of the unmodified node.

However, these similarities in mean interval and activation count do not imply identical output statistics. As shown in Fig. 11, the relative variability of the His bundle interval sequence remains dependent on pathway configuration, input mean interval, and autonomic state.

Overall, Fig. 12 reveals an asymmetric contribution of the two pathways under the investigated conditions. Removing SP produces a more pronounced reduction in output transmission than removing FP, particularly at higher *γ* values. Nevertheless, the relative importance of each pathway depends on the parameter conditions and the filtering measure considered.

### 2.6. Distribution of blocked and conducted atrial impulses

Figure 13 provides a complementary characterization of AV nodal filtering by showing the distribution of incoming atrial impulses among four possible outcomes: block in the TC region, block within the downstream AV node, conduction to the His bundle through the FP, and conduction through the SP. The results are presented for the unmodified dual-pathway AVN and the two single-pathway configurations, over a range of mean AA intervals *µ*_AA_ = 45–125 ms and ANS coefficients *γ*.

**Figure 13:**
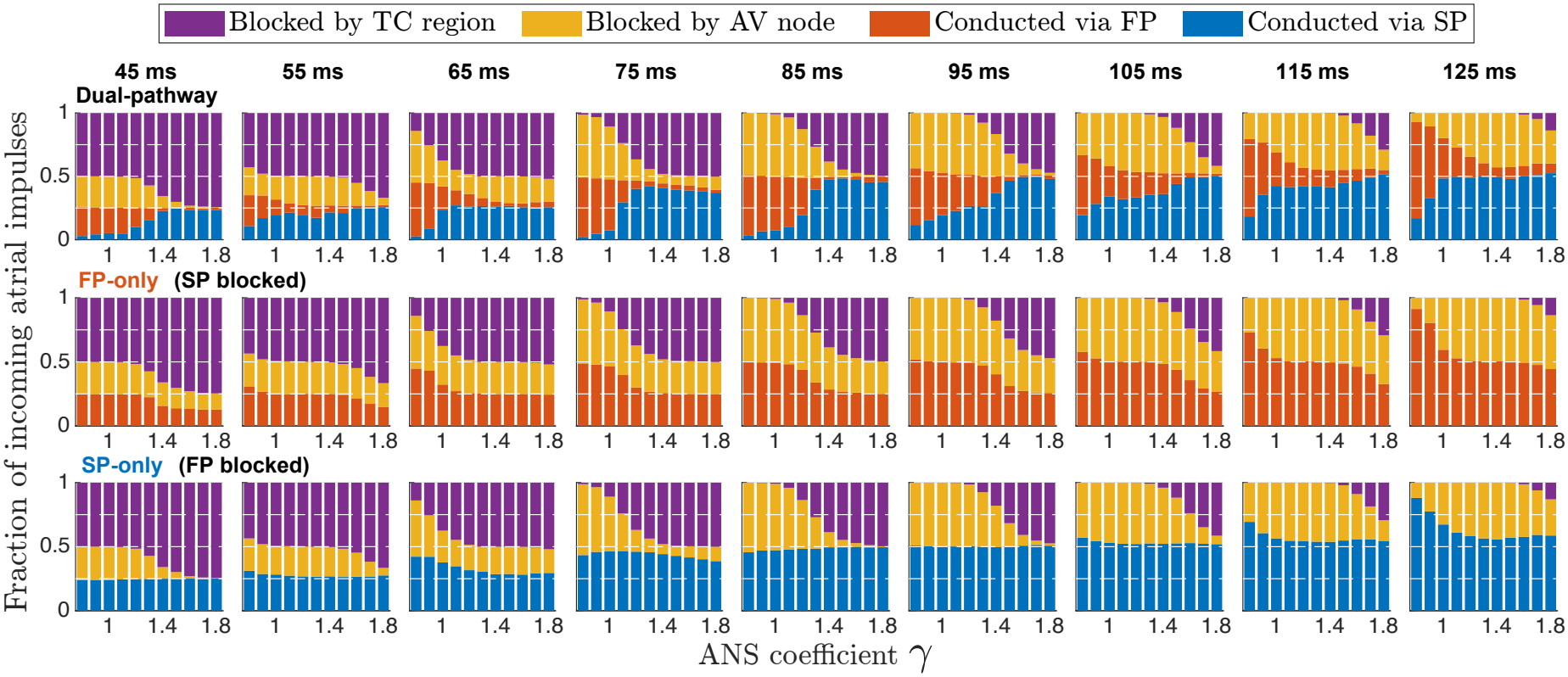
Distribution of blocked and conducted atrial impulses in the unmodified dual-pathway AVN (top row), FP-only configuration following selective SP blockade (middle row), and SP-only configuration following selective FP blockade (bottom row). Results are presented for mean AA intervals *µ*_AA_ = 45–125 ms (10 ms increments) as functions of the ANS coefficient *γ*. Each stacked bar represents the normalized fraction of incoming atrial impulses assigned to one of four outcomes: block in the transitional cell region (purple), block within the downstream AV node (yellow), conduction to the His bundle through the FP (red), or conduction through the SP (blue). The four fractions sum to unity. At corresponding input and ANS conditions, the fraction blocked in the transitional region remains similar across the three configurations, whereas the distribution of downstream block and pathway-mediated conduction depends on which pathway is available.

For all three configurations, the proportion of impulses blocked in the transitional region is similar at corresponding input and ANS conditions. This indicates that selective pathway blocking has little effect on the primary filtering occurring upstream of the FP and SP. The proportion of TC-blocked impulses depends strongly on the mean AA interval, being greatest at the shortest input intervals and generally decreasing as *µ*_AA_ increases.

The remaining impulses reach the distal (downstream) AV nodal region, where they are either blocked or conducted to the His bundle through one of the available pathways. The relative proportions of these outcomes depend on both the incoming mean AA interval and the ANS state, demonstrating that additional filtering occurs after the transitional region.

In the unmodified configuration, the fractions of impulses conducted through the FP and SP change with the ANS coefficient. In particular, increasing *γ*, which corresponds to increasing parasympathetic influence, reduces the relative contribution of the FP, consistent with its more pronounced autonomic dependence of refractoriness. The proportion conducted through the SP consequently becomes more prominent under these conditions.

The two single-pathway configurations further illustrate the asymmetric contributions of the pathways. In the FP-only configuration, the absence of SP conduction results in a different distribution between downstream block and successful FP-mediated transmission. Conversely, the SP-only configuration preserves a comparatively large proportion of His bundle activations under conditions where the FP-only configuration exhibits more pronounced downstream filtering. These differences align with the relative transmission ratios shown in Fig. 12.

Taken together, Fig. 13 demonstrates that AV nodal filtering consists of sequential stages of impulse rejection and conduction that depend on specific pathways. The proportion of incoming impulses blocked in the transitional region remains largely unchanged after selective pathway blockade. In contrast, the subsequent distribution of blocked and conducted impulses depends on pathway availability and autonomic state. Therefore, the overall transmission efficiency of the AV node represents the combined effects of primary filtering in the transitional region and additional filtering within the nodal pathways.

## 3. Discussion

### 3.1. Principal findings and multistage AVN filtering

In this study, we investigated the filtering function of the AVN during AF using a computational model of the rabbit cardiac conduction system incorporating fast and slow pathways and ANS modulation. By applying atrial activation sequences with prescribed statistical and temporal characteristics, we examined how the mean atrial interval and ANS state affect impulse propagation, interval distributions, and the proportion of impulses reaching the His bundle.

The principal finding is that AV nodal filtering represents a multistage transformation of the incoming atrial activation sequence. Filtering begins in the transitional region, before impulses enter the fast and slow pathways, and is followed by additional filtering associated with pathway-dependent recovery, conduction delays, and interactions between propagating wavefronts. Selective pathway blockade demonstrates that the two pathways make distinct contributions to this process. Furthermore, changes in mean His-bundle interval, transmission fraction, and coefficient of variation are not necessarily proportional, indicating that no single statistical measure adequately characterizes AV nodal filtering.

The filtering observed in the transitional region is particularly relevant. The TT interval distributions frequently exhibit peaks or shoulders near multiples of the mean AA interval, consistent with the omission of incoming impulses due to incomplete recovery of the transitional cells. Similar filtering behavior has been considered in previous models of ventricular response during AF [23]. In the present model, the spatial representation of transitional cells and their connections to the two pathways allow this initial filtering stage to be distinguished from subsequent pathway-dependent conduction.

These results are consistent with the concept of concealed conduction, whereby impulses that fail to propagate through the entire AVN can nevertheless modify the excitability and conduction of subsequent activations. Experimental investigations have demonstrated the importance of electrotonic interactions in this process [3, 4]. The similar proportions of impulses blocked in the transitional region across the intact and selectively blocked configurations further support the interpretation that primary filtering occurs upstream of the FP and SP.

### 3.2. Contributions of the fast and slow pathways

The selective pathway blocking experiments demonstrate an asymmetric contribution of the FP and SP to AV nodal filtering. Within the investigated parameter range, blocking SP produces a greater reduction in the number of His bundle activations and a more pronounced increase in the mean HH interval than blocking FP. Conversely, the SP-only configuration maintains mean HH intervals and transmission counts relatively close to those of the unmodified node under several conditions. These findings indicate that the two pathways are not functionally interchangeable and that their relative contributions depend on their refractory properties, conduction characteristics, and autonomic state.

This observation is consistent with previous clinical investigations of AV nodal modification during AF. Rokas et al. examined the relationship between RR interval variation and the outcome of AV nodal modification in patients with chronic AF [24]. Camm et al. demonstrated that SP ablation alters the relationship between ventricular rate and rhythm irregularity, providing evidence for the contribution of dual-pathway physiology to the ventricular response during AF [25]. Earlier studies also reported changes in ventricular rate following SP ablation, although the magnitude of this effect depends on the electrophysiological properties of the remaining pathway [26, 27]. These clinical observations are qualitatively consistent with the present simulation results. Nevertheless, the effects obtained in the model should not be interpreted as quantitative predictions of clinical ablation outcomes, since the simulated pathway blockade does not reproduce all structural and electrophysiological consequences of anatomical ablation.

An additional finding concerns the occurrence of multimodal distributions of the HH interval. These distributions remain evident even after selectively blocking either pathway and are particularly pronounced in the SP-only configuration (see Fig. 10). This indicates that multiple peaks in the data do not necessarily imply that conduction is occurring simultaneously through both functional pathways. Instead, intermittent transmission through a single pathway, combined with the temporal structure of the incoming atrial sequence and the pathway-dependent recovery, can also lead to distinct populations of output intervals. This finding refines the interpretation of bimodal RR histograms, which should not be viewed as definitive evidence of dual-pathway conduction [28, 29] The relationships between predominant RR intervals and multiples of atrial cycle lengths reported in previous studies [30, 31] also suggest that both pathway-dependent conduction and the temporal organization of atrial input may contribute to histogram morphology.

### 3.3. Autonomic modulation and statistical characterization of AVN filtering

The simulations demonstrate that autonomic modulation changes both the overall refractory properties of the AVN and the relative electrophysiological characteristics of its different regions. The FP exhibits a more pronounced dependence of refractoriness on the ANS coefficient than the SP. Consequently, increasing *γ*, which in the model corresponds to increased parasympathetic influence, reduces the relative contribution of FP-mediated conduction, while SP-mediated conduction becomes more prominent. Changes in transitional-region refractoriness additionally modify the proportion of atrial impulses reaching the downstream pathways.

These findings complement previous experimental and computational investigations of ANS influences on AV nodal conduction [16]. Plappert et al. developed a human AV nodal network model incorporating autonomic modulation and demonstrated the importance of changes in refractoriness and conduction delay in reproducing autonomic-associated alterations in RR interval characteristics during AF [9].

Previous computational studies have also investigated ventricular rate control by modifying AV nodal electrophysiological properties, including pharmacological changes in ionic currents [32]. Together, these studies emphasize the importance of considering both conduction and recovery mechanisms when examining autonomic or pharmacological modulation of AV nodal function.

An important consequence of these mechanisms is that the statistical characteristics of the output sequence do not necessarily change proportionally. The mean HH interval describes the average reduction in activation rate, whereas the transmission fraction quantifies the proportion of incoming impulses reaching the His bundle. The coefficient of variation provides complementary information about relative interval variability. In the present simulations, these measures exhibit different dependencies on the input mean interval and ANS state. For example, the SP-only configuration may produce mean HH intervals and transmission counts close to those of the unmodified node while retaining different relative interval variability.

The dependence of AV nodal filtering on atrial input rate is also supported by clinical observations. Bootsma et al. investigated RR interval characteristics during AF at rest and exercise [31], while Masè et al. demonstrated that changes in atrial rate modify AV coupling patterns and conduction ratios, with associated changes in ventricular interval variability [33]. These observations emphasize that the ventricular response cannot be understood solely from the average atrial rate. Similarly, previous clinical investigations have considered the use of RR interval statistics for characterizing AV nodal physiology and evaluating pathway modification [24, 25].

From a signal-processing perspective, the present findings support the interpretation of the AVN as a non-linear, state-dependent filter rather than a simple rate-reduction mechanism. Statistical models have previously been developed to estimate AV nodal properties and pathway-specific parameters from RR interval recordings during AF [7, 8]. The present cellular model provides a complementary mechanistic framework for interpreting such statistical characteristics by explicitly representing impulse propagation through the transitional region and parallel conduction pathways. In this context, mean interval scaling, transmission fractions, and coefficient of variation should be regarded as complementary descriptors of AV nodal filtering rather than interchangeable measures.

### 3.4. Limitations and implications

Several limitations should be considered. First, the model represents rabbit cardiac conduction tissue, and direct extrapolation to human AV nodal physiology requires caution. The investigated AF mean intervals were estimated by scaling human values according to the relative normal sinus rates of the two species, rather than from direct measurements of rabbit AF activity. Second, the simplified two-variable Aliev–Panfilov equations do not explicitly reproduce all ionic mechanisms underlying excitation, recovery, and autonomic modulation. Third, the ANS influence is represented by a single coefficient applied simultaneously to multiple model regions. Consequently, the model does not resolve independent sympathetic and parasympathetic effects or their regional differences.

Furthermore, the synthetic atrial activation sequences reproduce prescribed distributional and short-term auto-correlation characteristics but do not account for all possible nonstationarity and patient-specific variability during AF. The calculated mean-AA-referenced effective refractory periods (*ERP*_AA_) are operational estimates obtained using a modified S1S2 protocol. They do not reproduce the irregular activation history characteristic of AF. Finally, the model terminates at the His-bundle region and does not explicitly simulate subsequent His-Purkinje and ventricular conduction. Therefore, HH interval statistics should not be interpreted directly as predictions of clinical RR interval distributions.

Despite these limitations, the model provides a framework for examining how atrial input statistics, regional recovery properties, pathway availability, and autonomic modulation jointly determine the transformation of atrial excitation. The results demonstrate that AV nodal filtering involves successive stages of impulse rejection and pathway-dependent conduction, and that its characterization requires consideration of output rate, transmission probability, and interval variability. Further validation against experimental and clinical electrophysiological measurements will be necessary to establish the applicability of these findings to human AF.

## 4. Conclusion

This study demonstrates that AV nodal filtering during atrial fibrillation is a multistage, autonomically regulated process determined by the interaction between atrial input characteristics, regional refractory properties, and the availability of fast and slow conduction pathways. Filtering begins in the transitional region and is further modified by pathway-dependent conduction and block. The contributions of the two pathways are asymmetric and depend on the autonomic state and incoming atrial interval.

An important finding is that bimodal HH interval distributions are not a specific signature of dual-pathway conduction. They can emerge from the interaction of irregular atrial input, transitional-region filtering, and the recovery dynamics of a single available pathway. This behavior is particularly evident in the SP-only configuration, demonstrating that complex output interval distributions do not necessarily imply simultaneous conduction through two pathways.

The results also show that mean-interval scaling, impulse-transmission fraction, and coefficient of variation provide complementary information about AV nodal filtering and cannot be replaced by a single rate-based measure. The proposed computational approach therefore provides a mechanistic framework for interpreting the transformation of irregular atrial activation sequences during AF and investigating the relationships between AV nodal electrophysiology and the statistical properties of its output.

## CRediT authorship contribution statement

**Maxim Ryzhii:** Writing original draft, Writing review & editing, Visualization, Validation, Software, Investigation, Data curation, Supervision. **Elena Ryzhii:** Writing original draft, Writing review & editing, Methodology, Investigation, Conceptualization, Formal analysis.

